# Hypoxic Upregulation of *ERO1A* Contributes to Pulmonary Artery Endothelial Damage and Promotes Pulmonary Hypertension

**DOI:** 10.64898/2026.12.01.770684

**Authors:** Ruixian Wu, Han Yan, Yuanyuan Dong, Yiwen Zhang, Sujian Cao, Jian Wang

## Abstract

**Background:** Hypoxia-associated pulmonary vascular disease involves endothelial dysfunction; however, the hypoxic responses and underlying mechanisms across different origins of vasculature remain poorly understood. This study investigated the hypoxic regulation of *ERO1A* in the pulmonary artery and its relationship with *EPAS1* regulation, cellular stress, and apoptosis.

**Methods:** Hypoxia-induced functional and transcriptional responses were compared between rat pulmonary artery and mesenteric artery endothelial cells. Mechanistic investigations involved *Epas1* and *Ero1a* silencing, promoter-reporter assays, and chromatin-based analyses. The effects of EN460 treatment on right ventricular systolic pressure (RVSP), vascular remodeling, and endothelial phenotypes were assessed in mice exposed to chronic hypoxia.

**Results:** Identical hypoxic conditions caused greater losses of wound closure and tube formation in rat pulmonary artery than mesenteric artery endothelial cells. Rat transcriptomes showed a pulmonary artery-biased *Ero1a* response, also observed in an independent human hypoxia model. *Epas1* silencing reduced hypoxic Ero1α expression, and HRE-like site mutations attenuated *EPAS1*-associated promoter reporter responses. *Ero1a* silencing was accompanied by downregulation of stress proteins and apoptosis in hypoxic endothelial cells. Treatment of EN460 significantly improved the PH pathogenesis in a chronic hypoxia-exposed mouse model, with corresponding tube formation, wound closure, and apoptosis changes in endothelial cells isolated after treatment.

**Conclusions:** Hypoxic *ERO1A* responses vary by vascular origin and involve *EPAS1*-associated regulation. *Ero1a* silencing reduces endothelial stress and apoptosis under the tested hypoxic conditions. EN460 treatment improves pulmonary circulation, vascular structure, and the state of endothelial cells from treated mice.

**What Are the Clinical Implications?:** In hypoxic pulmonary hypertension, protection of the endothelium may represent a complementary therapeutic strategy alongside treatment of the underlying lung disease. The beneficial effects observed with EN460 in mice support further investigation of more selective Ero1α-targeted approaches, with careful consideration of the physiological role of Ero1α in maintaining normal oxidative protein folding.

## Introduction

Pulmonary hypertension (PH) associated with lung disease and/or hypoxia is classified as group 3 PH, with etiologies and clinical settings distinct from those of group 1 pulmonary arterial hypertension (PAH) ^1,2^. Even when criteria for severe disease are not met, lung disease-associated PH is associated with greater symptom burden, hospitalization risk, and poor prognosis ^3–5^. Current management primarily focuses on optimizing treatment of the underlying lung disease and correcting hypoxemia ^2,5^. Pulmonary vascular remodeling associated with sustained hypoxia can increase pulmonary circulatory resistance, a process closely related to endothelial function ^6–8^. The vascular endothelium senses changes in oxygen tension, regulates vascular tone, and engages in signaling crosstalk with vascular smooth muscle cells ^9,10^. Endothelial dysfunction caused by sustained hypoxia may promote further vascular injury and structural remodeling ^11–14^.

Endothelial molecular characteristics vary across organs and vascular beds ^15–19^. The same hypoxic stimulus may therefore cause different degrees of functional impairment in different endothelial populations. Comparing pulmonary arterial endothelium with endothelium from other vascular origins under identical exposure conditions can help identify origin-associated vulnerability in the pulmonary vasculature. Hypoxia-inducible factor 2α (HIF-2α), encoded by *EPAS1*, is an important regulator of pulmonary vascular oxygen sensing ^20,21^. Previous studies have shown that pulmonary endothelial HIF-2α deletion attenuates chronic hypoxic PH, while pulmonary vascular remodeling in models of endothelial and hematopoietic PHD2 deletion is also closely associated with HIF-2α signaling ^22,23^. But the downstream molecular processes through which oxygen-sensing signals translate into origin-associated endothelial stress and functional impairment remain poorly defined.

*ERO1A* encodes the endoplasmic reticulum oxidoreductase Ero1α, which promotes disulfide bond formation and correct folding of nascent proteins by reoxidizing protein disulfide isomerase (PDI) ^24,25^. Molecular oxygen serves as the electron acceptor in this reaction, sustaining the oxidative folding cycle with possible concomitant hydrogen peroxide production ^26,27^. Through these reactions, Ero1α participates in the maturation of secreted and membrane proteins while remaining closely linked to endoplasmic reticulum redox homeostasis. Previous studies have shown that hypoxia can induce Ero1α expression, alter protein folding and secretory adaptation ^28–30^, and be associated with cell death during persistent stress ^31,32^. A recent study reported that *Ero1a* in rat pulmonary arterial smooth muscle cells contributes to the development of hypoxia and monocrotaline-induced PH ^33^. However, it remains unclear whether pulmonary arterial endothelial cells exhibit differential hypoxic *ERO1A* responses according to vascular origin, and how this response relates to *EPAS1*-associated regulation, endothelial stress, and apoptosis.

We therefore hypothesized that HIF-2α-dependent induction of *ERO1A* contributes to ER stress and apoptosis in hypoxic pulmonary arterial endothelial cells. We compared endothelial cells from different vascular beds to study this response and examined the effects of EN460 in experimental hypoxic PH.

## Methods

### Cell models and functional assays

CD31-positive endothelial cells were isolated from distal pulmonary arteries (rPAECs) and mesenteric arteries (rMAECs) of male Sprague-Dawley rats aged 6 to 8 weeks (Figure 1A). Cells at passage 3 were used for experiments. Wound closure was measured after 12 h of normoxia or 1% O₂ exposure, whereas total segment length and node number were measured 6 h after seeding in the tube formation assay..

**Figure 1.**
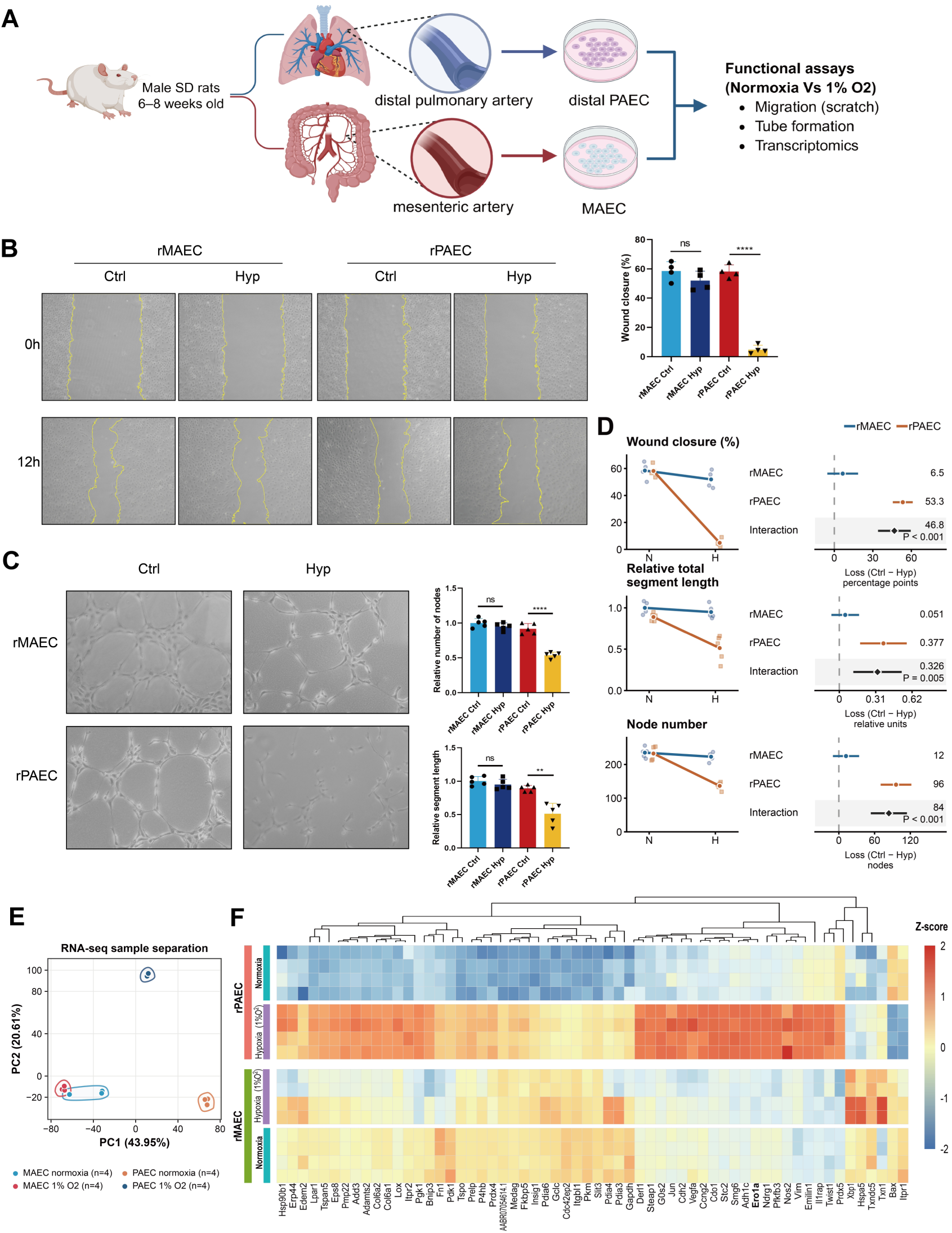
Endothelial responses to hypoxia across vascular origins. (A) Isolation of rPAEC and rMAEC and experimental design. (B) Images of the same wound fields at 0 and 12 h under normoxia (Ctrl) or 1% O₂ (Hyp), with wound closure quantification. (C) Tube formation, relative total segment length, and node number at 6 h after seeding. (D) Hypoxia-associated functional changes in wound closure, relative total segment length, and node number. Small points on the left represent individual measurement records, whereas large solid points connected by lines represent group means rather than paired observations (wound closure, n=4 per group; tube formation, n=5 per group). Total segment lengths in all four groups were divided by the normoxic rMAEC mean, applying the same scaling to the records on the left and the effects and intervals on the right. Blue denotes rMAEC, whereas orange denotes rPAEC. On the right, circles indicate within-cell-type simple effects calculated as normoxia minus hypoxia, black diamonds indicate the interaction calculated as rPAEC loss minus rMAEC loss, horizontal lines indicate pointwise 95% CIs, and the dashed line marks zero. Wound closure effects are expressed in percentage points, length effects in relative units, and node effects as node counts. Two-sided Welch–Satterthwaite contrasts were retained, with Holm adjustment applied to the three interaction tests (P<0.001, P=0.00484, and P<0.001, respectively) and separately to the six simple effects. (E) PCA displayed the 16 primary-model libraries with 4 independent rat-derived libraries per group. PC1 and PC2 explain 43.95% and 20.61% of variance, respectively. (F) Z-score heatmap of 60 genes in the 16 primary-model libraries. Bar plots in B and C show mean±SD, with brackets comparing Ctrl and Hyp within each cell type. Two-sided unpaired Student t tests were used for wound closure, node number in both cell types, and rMAEC tube length, whereas a two-sided Welch t test was used for rPAEC tube length. ns, P≥0.05; **, P<0.01; ****, P<0.0001.

### Transcriptomic and candidate molecule analyses

Rat RNA sequencing compared rPAECs and rMAECs under normoxia or 1% O₂ for 24 h, with four independent rat-derived libraries per group (Table S1). The DESeq2 model included cell type, hypoxia, and their interaction, defined as the hypoxic response in rPAEC minus that in rMAEC ^34^. The GSE163827 dataset ^35^ included untransfected human pulmonary arterial endothelial cells (HPAECs) and human brain microvascular endothelial cells (HBMVECs) exposed to normoxia or 0.2% O₂ for 24 h, with 3 libraries per group (Table S1). Differential expression in GSE163827 was analyzed using edgeR ^36^. Rat interaction Wald statistics were used to rank genes for GSEA ^37^. Additional transcriptomic analyses are described in the Supplemental Methods.

### *EPAS1*-associated transcriptional regulation

HIF-2α CUT&Tag was performed with antibody ab243861 after 24 h at 1% O₂ in rat rPAEC and rMAEC ^38^. Human pulmonary arterial endothelial cells (HPAECs) were used for dual-luciferase reporter assays and ChIP-qPCR. Reporter assays compared wild-type human *ERO1A* promoter constructs with constructs carrying mutations at HRE-like sites by measuring Firefly/Renilla in the presence or absence of an *EPAS1* expression plasmid. ChIP-qPCR was performed after 24 h at 1% O2 using ab243861 to immunoprecipitate HIF-2α-associated chromatin, with IgG and Input controls for analysis of the P1–P3 regions.

### Gene silencing, immunoblotting, and apoptosis

*Epas1* silencing was assessed in normoxic siNC, hypoxic siNC, and hypoxic siEpas1 rPAECs. For *Ero1a* silencing, rPAECs received siEro1a or nontargeting control siRNA (siNC) under normoxia or hypoxia. Cells were transfected using Lipofectamine 3000 at a final siRNA concentration of 20 nM. After medium replacement at 6 h, cells were cultured under the designated oxygen conditions for 24 h. Proteins were assessed by Western blot and normalized within each of two experimental batches. Apoptosis was measured by Annexin V-FITC/PI staining, with Q2 + Q3 representing total apoptosis.

### Chronic hypoxic PH model and EN460 treatment

Male C57BL/6J mice aged 6 to 8 weeks (Shanghai Model Organisms Center, Inc.) were assigned to normoxia + vehicle (Ctrl+Veh), normoxia + EN460 (Ctrl+EN460), hypoxia + vehicle (Hyp+Veh), or hypoxia + EN460 (Hyp+EN460). Exposure to 21% or 10% O₂ lasted 4 weeks. EN460 (20 mg/kg/day in 0.5% carboxymethylcellulose sodium) or vehicle was administered by gavage during the final 2 weeks. Six mice per group were included in the hemodynamic and echocardiographic analyses at week 4. The Animal Center of Guangzhou Medical University approved the animal experiments (GY2025-279). Additional animal experimental reporting is provided in the Supplemental Material.

### Hemodynamics and right ventricular assessment

After 4 weeks of treatment, mice were anesthetized with isoflurane (4% for induction and 2% for maintenance). Right ventricular pressure was recorded through the right jugular vein for 2 min after waveform stabilization. Right ventricular systolic pressure (RVSP) was calculated from five representative stable cardiac cycles. Echocardiography (Vevo2100) measured the pulmonary artery acceleration time/ejection time ratio (PAT/PET), tricuspid annular plane systolic excursion (TAPSE), cardiac output, and right ventricular free-wall thickness in diastole and systole. The Fulton index was calculated as the right ventricular mass divided by the combined mass of the left ventricle and interventricular septum.

### Pulmonary vascular histology and Ero1α immunohistochemistry

Lung tissue was fixed in 4% paraformaldehyde and embedded in paraffin. Hematoxylin and eosin (H&E)-stained sections were analyzed using ImageJ. Five vessels from each of the 0–50 μm and 50–100 μm diameter strata were measured on one section per mouse. The mean percentage wall thickness for each stratum was calculated per mouse. Ero1α immunohistochemical staining in lung tissue was quantified as average optical density (AOD) and the proportion of positively stained area (%Area).

### Statistical analysis

Normality and homogeneity of variance were assessed using the Kolmogorov-Smirnov and Bartlett tests, respectively. Differences between 2 groups were assessed by t tests, whereas comparisons involving ≥3 groups used one-way analysis of variance with Tukey multiple comparisons. Data are expressed as mean±SD, with P values shown in the figures. Each point in the bar plots represents an independent biological replicate.

## Results

### Endothelial responses to hypoxia vary depending on the vascular bed of origin

Wound closure was comparable in rPAECs and rMAECs under normoxia, but hypoxia markedly reduced closure in rPAECs and had no significant effect in rMAECs (Figure 1B, Figure S1). A similar difference was observed in tube formation. Both total segment length and node number decreased in hypoxic rPAECs, whereas neither measure changed significantly in rMAECs (Figure 1C, Figure S2). Interaction analysis confirmed greater hypoxic losses in rPAECs for all three functional measures (Figure 1D, Table S2). To examine the transcriptional basis of this difference, we compared the two endothelial populations by RNA sequencing. PCA distinguished rPAECs from rMAECs and showed a larger hypoxia-associated shift in rPAECs (Figure 1E). The 60-gene heatmap also distinguished expression patterns across the two cell types and oxygen conditions (Figure 1F).

### Hypoxia preferentially upregulates *ERO1A* expression in pulmonary arteries

*Ero1a* exhibited a pronounced response in pulmonary arteries in the rat RNA-seq cell type×hypoxia interaction model. Significant upregulation of *Ero1a* was seen in both cell types, but the magnitude of change was greater in rPAEC (Figure 2A, Table S3). However, this vascular origin-associated pattern was not shared by all hypoxia-responsive genes. *Ero1a* and *Epas1* were relatively elevated in hypoxic rPAEC, whereas *Hif1a* did not exhibit the same direction of change (Figure 2B, Figure S3A). Additional rat transcriptomic comparisons are shown in Figure S4.

**Figure 2.**
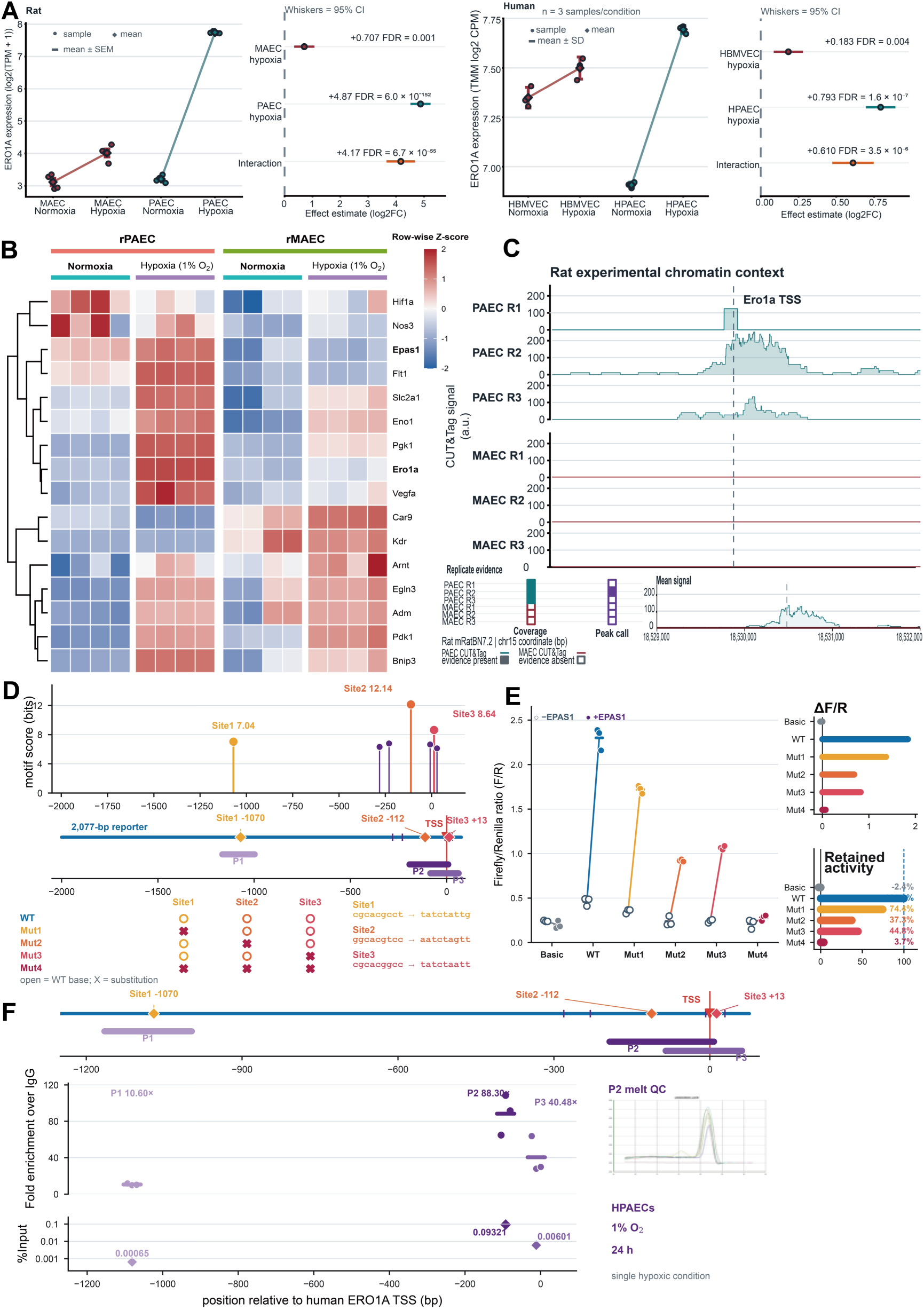
*ERO1A* responses to hypoxia and *EPAS1*-associated regulation. (A) *ERO1A* expression, within-cell-type hypoxic effects, and hypoxia interaction effects calculated as rPAEC minus rMAEC in rats and HPAEC minus HBMVEC in human GSE163827 cells. Rat expression is shown as log₂(TPM+1), mean±SD, for 4 independently derived libraries per group, whereas human expression is shown as TMM log₂CPM, mean±SD, for 3 GEO libraries per group. Effect intervals represent the rat effect±1.96 model SE and approximate human intervals based on QLF-derived SE. (B) Z-score heatmap of 16 HIF/hypoxia-related genes. (C) HIF-2α CUT&Tag replicate tracks, mean signal, and local peak status at the *Ero1a* locus, with 3 biological replicates per cell type. (D) Three HRE-like sites in human *ERO1A* and the 2077 bp reporter construct, with WT denoting wild type, Mut1–3 the individual site mutants, and Mut4 the triple-site mutant. P1–P3 cover the three target sites, respectively. (E) Basic, WT, and Mut1–4 were cotransfected with pRL-TK into human PAECs, with ±EPAS1 indicating the presence or absence of the pcDNA3.1(h)EPAS1 expression plasmid and Firefly/Renilla measured after 48 h. Points represent the 3 listed readings per condition, for which independent biological replication was not established. The right panels show ΔF/R, the mean difference between +EPAS1 and −EPAS1, and relative activity with the WT difference set to 100%. (F) HIF-2α ChIP-qPCR with antibody ab243861 in human PAECs after 24 h under conditions indicating 1% O₂. The upper plot shows enrichment over IgG for 3 qPCR readings, whereas the lower plot shows reported mean %Input alongside the P2 melting curve.

The independent human GSE163827 dataset compared HPAEC and HBMVEC responses to 0.2% O₂ for 24 h. *ERO1A* exhibited a more pronounced increase in HPAECs. Although the rat and human models used different nonpulmonary endothelial comparators, hypoxic induction of *ERO1A* was mostly seen in pulmonary arteries (Figure 2A, Figure S5, Table S3).

### Hypoxia upregulates Ero1α via an *EPAS1*-dependent mechanism

Since marked HIF-2α upregulation was observed predominantly in pulmonary arterial endothelial cells following hypoxic exposure, to examine the relationship between the Ero1α response and HIF-2α, we first analyzed HIF-2α CUT&Tag signals in rat endothelium. All three rPAEC libraries collected after exposure to 1% O₂ showed local coverage at the *Ero1a* locus, with a local peak detected in one library. No corresponding peak was detected in rMAEC libraries (Figure 2C, Table S4). This finding provided evidence of locus association in rat pulmonary arterial endothelium. Additional regulatory records and regional CUT&Tag profiles are shown in Figure S3B–D.

Promoter reporter assays in human PAECs examined the contribution of HRE-like sequences to *EPAS1*-associated responses. Co-transfection with *EPAS1* increased wild-type *ERO1A* promoter reporter activity relative to the condition without the *EPAS1* expression plasmid. Mutation of each of the three HRE-like sites reduced the magnitude of induction (Figure 2D–E, Table S4). In the same human cell setting, HIF-2α ChIP-qPCR yielded amplification readings from immunoprecipitated chromatin at the P1–P3 regions and detected HIF-2α-associated chromatin enrichment over IgG at P2 (Figure 2F, Table S4). Consistent with the transcriptomic and locus findings, hypoxia increased HIF-2α and Ero1α protein levels in rPAECs. Ero1α induction was smaller in rMAECs (Figure 3A, Figure S6A, Table S5). *Epas1* silencing markedly reduced both HIF-2α and Ero1α in hypoxic rPAECs, indicating that hypoxic induction of Ero1α depends in part on *Epas1* expression (Figure 3B, Figure S6B, Table S5).

**Figure 3.**
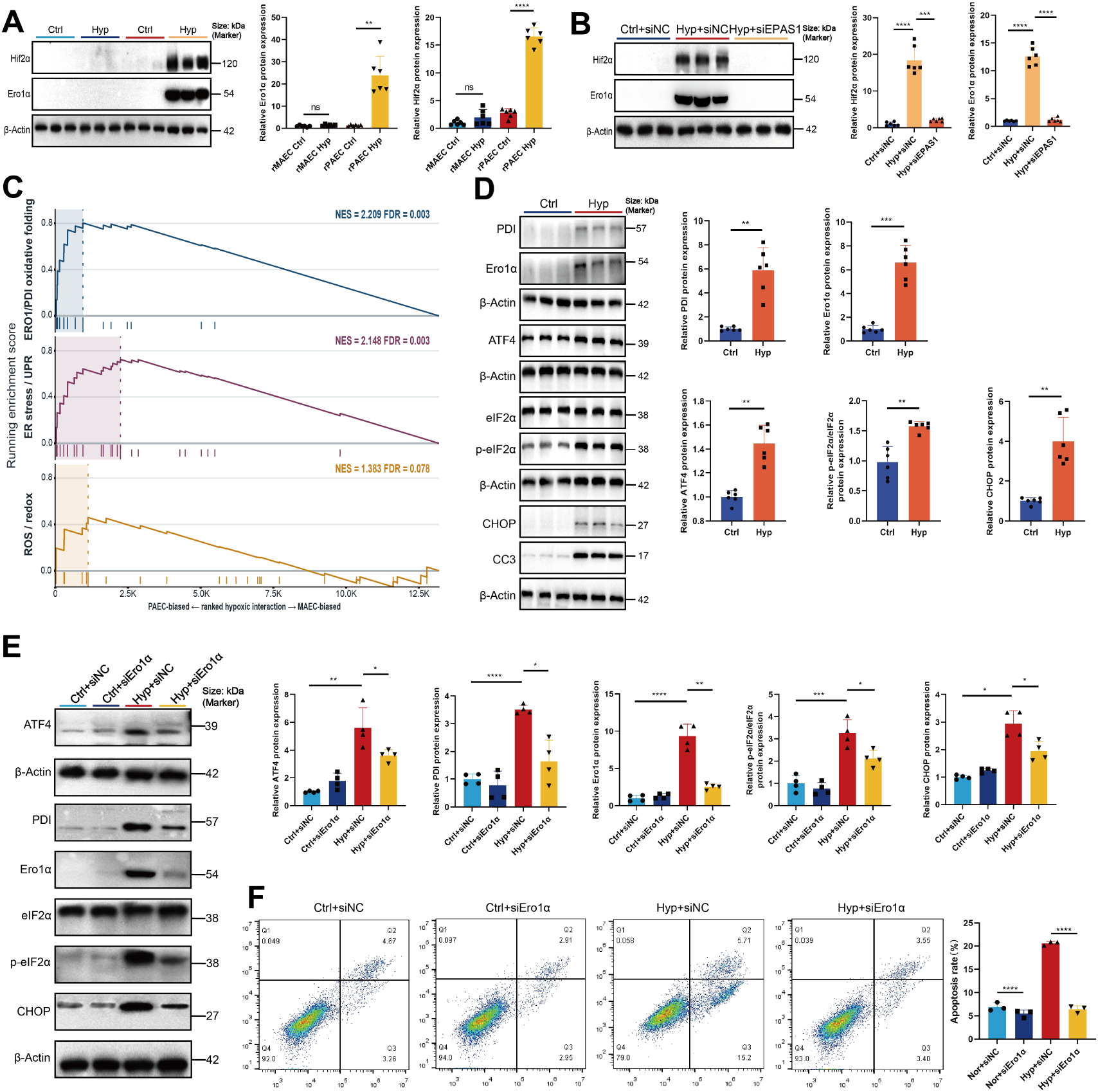
Stress-related proteins and apoptosis following *Epas1* and *Ero1a* perturbation. (A) Western blots of HIF-2α/Ero1α in rMAEC and rPAEC under normoxia or hypoxia, with n=6 per group. (B) HIF-2α/Ero1α in normoxic siNC, hypoxic siNC, and hypoxic siEPAS1 groups, n=6. (C) GSEA ranked by the rat cell type×hypoxia interaction without gene silencing, showing FDR<0.05 for ERO1/PDI and UPR but not ROS/redox. (D) Stress-related proteins in normoxic and hypoxic rPAEC, n=6. (E) ATF4, PDI, Ero1α, eIF2α, p-eIF2α, and CHOP in siNC and siEro1a groups under normoxia or hypoxia, n=4. (F) Annexin V-FITC/PI flow cytometry and total apoptotic fraction (Q2+Q3) in the four groups, n=3. Each n denotes biological replicates derived from independent rats, with bar plots showing mean±SD. β-actin is the indicated loading control, with p-eIF2α normalized to total eIF2α and each protein normalized within the two experimental batches. ns, P≥0.05; *, P<0.05; **, P<0.01; ***, P<0.001; ****, P<0.0001

### *Ero1a* silencing attenuates hypoxia-induced ER stress responses and apoptosis

Transcriptomic analysis of rat endothelial cells revealed that module scores for ERO1/PDI oxidative folding and ER stress/UPR showed significant positive cell type × hypoxia interactions (Figure S7A, Table S6). GSEA identified significant positive enrichment of the ERO1/PDI and ER stress/UPR gene sets (Figure 3C). Leading-edge gene-set overlaps and expression patterns are shown in Figure S8, and the corresponding enrichment curves are shown in Figure S9A–B. The *ERO1A* core downstream gene set was also significantly positively enriched (Figure S9C). By comparison, the ROS/redox gene set did not meet the FDR<0.05 threshold (Figure S9D). The CHOP/apoptosis gene set also did not meet this threshold in GSEA (Figure S10D, Table S6).

Stress-related proteins were examined in rPAEC exposed to hypoxia. Hypoxic exposure increased PDI, ATF4, CHOP, and cleaved caspase-3, together with the p-eIF2α/eIF2α ratio (Figure 3D, Figure S6C, Table S5). These changes were consistent with the endoplasmic reticulum proteostasis response suggested by the transcriptomic analysis. We then silenced *Ero1a* in rPAEC, reducing Ero1α, PDI, ATF4, CHOP levels and the p-eIF2α/eIF2α ratio under hypoxia (Figure 3E, Figure S6D, Table S5). It also significantly reduced apoptosis (Figure 3F, Figure S11, Table S5).

### EN460 attenuates hypoxic pulmonary hypertension and pulmonary vascular remodeling

To assess the effects of in vivo Ero1α inhibition on pulmonary circulation, we established four animal groups: Ctrl+Veh, Ctrl+EN460, Hyp+Veh and Hyp+EN460. At the end of the 4-week experiment, RVSP was higher in hypoxic than normoxic vehicle-treated mice and EN460 significantly reduced RVSP in hypoxic mice (Figure 4A–B, Table S7). Echocardiography showed higher pulmonary artery acceleration time/ejection time ratios (PAT/PET), cardiac output, and tricuspid annular plane systolic excursion in Hyp+EN460 than in Hyp+Veh mice (Figure 4C–E, Figures S12–S13, Table S7). Right ventricular free walls were thinner in Hyp+EN460 mice than in Hyp+Veh mice during both diastole and systole (Figure 4E, Figure S13). Corresponding differences were also evident in right ventricular structure (Figure 4F, Table S7). H&E staining of lung tissue sections demonstrated that pulmonary vascular remodeling was attenuated by EN460 in hypoxic mice in both the 0–50 μm and 50–100 μm diameter strata (Figure 5A–B, Figure S14, Table S8). Additional liver and spleen histology is shown in Figure S15A. Furthermore, immunohistochemical analysis revealed lower average optical density (AOD) and a smaller percentage of Ero1α-positive area in lung sections from Hyp+EN460 mice (Figure 5C, Figure S15B, Table S8).

**Figure 4.**
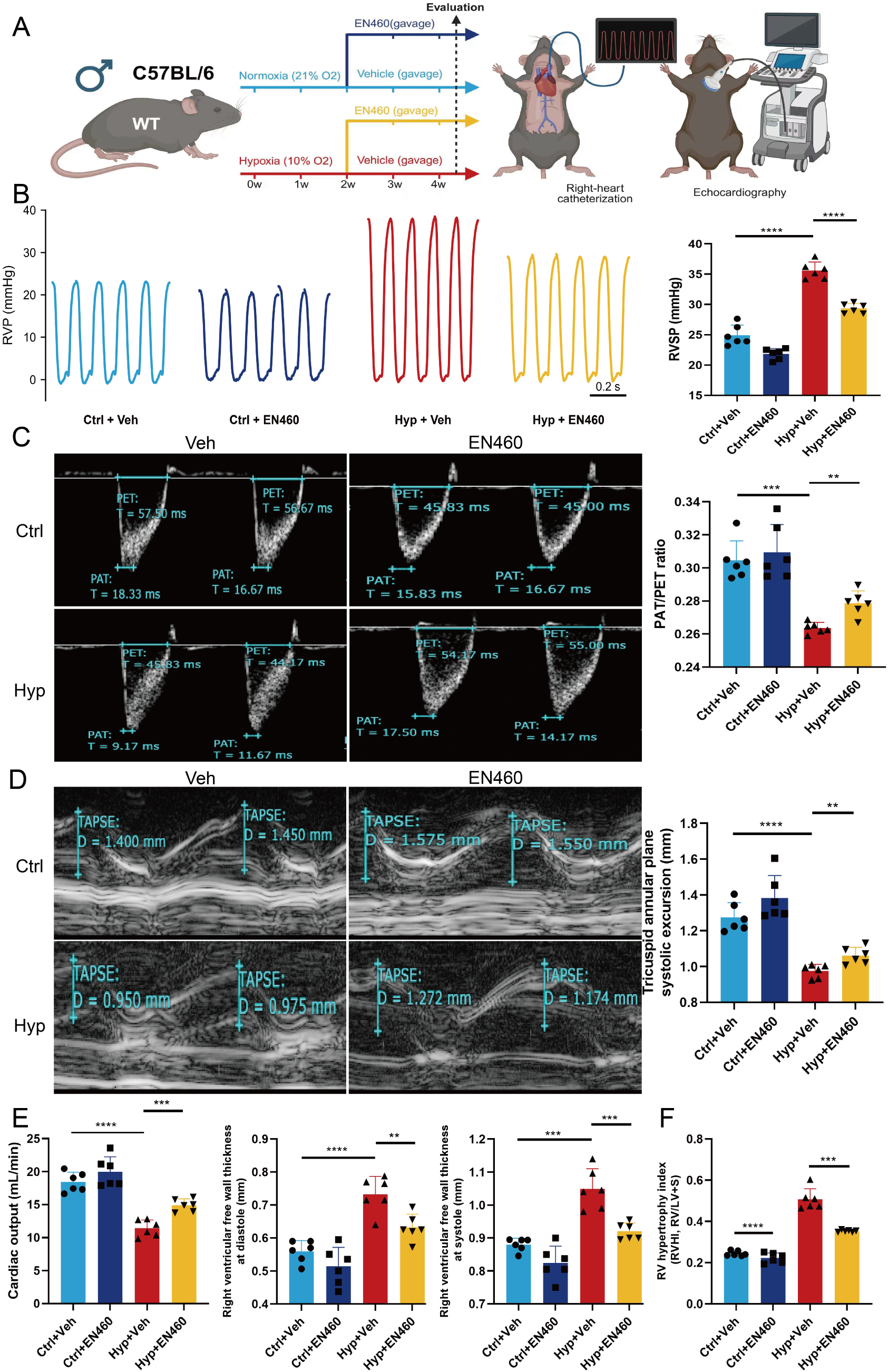
Pulmonary circulatory and right ventricular phenotypes after EN460 treatment. (A) Experimental design with 4 weeks of exposure to 21% or 10% O₂, with the Hypoxia–EN460 group receiving 20 mg/kg daily by gavage in 0.5% CMC-Na after 2 full weeks of hypoxia. (B) Right ventricular pressure waveforms and RVSP summary (mmHg), using mean Pmax from 5 representative stable cardiac cycles as the final value for each mouse. (C) Pulmonary arterial Doppler images and PAT/PET. (D) TAPSE (mm). (E) Cardiac output (mL/min) and diastolic/systolic right ventricular free wall thickness (mm). (F) Fulton index, RV/(LV+S). The four groups comprise Normoxia–vehicle, Normoxia–EN460, Hypoxia–vehicle, and Hypoxia–EN460, with 6 independent mice actually included per group in B–F and bar-plot errors defined as SD. Each echocardiographic parameter was averaged over at least 3 consecutive cardiac cycles. **, P<0.01; ***, P<0.001; ****, P<0.0001

**Figure 5.**
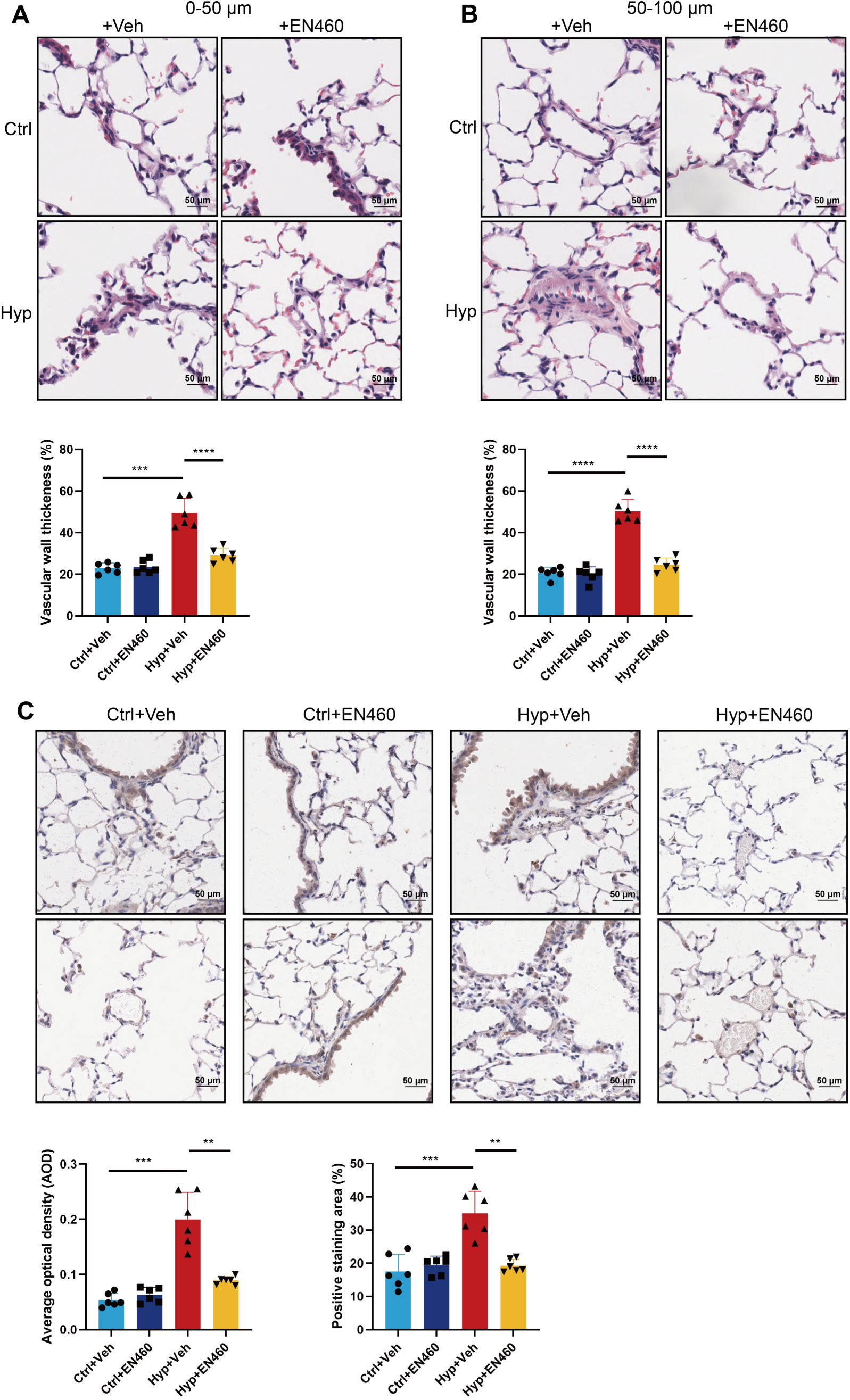
Pulmonary vascular remodeling and Ero1α immunohistochemistry. (A, B) HE-stained images and wall thickness percentages of pulmonary vessels in the 0–50 μm and 50–100 μm diameter strata, with 6 mice per group and 5 vessels measured per stratum per mouse to obtain within-mouse means. (C) Lung Ero1α IHC, AOD, and the proportion of positively stained area (%Area). The four groups comprise Normoxia–vehicle, Normoxia–EN460, Hypoxia–vehicle, and Hypoxia–EN460. Bar plots show mean±SD. Scale bars, 50 μm. **, P<0.01; ***, P<0.001; ****, P<0.0001

### EN460 treatment improves function and reduces apoptosis in lung endothelial cells isolated from hypoxic mice

To assess endothelial function after in vivo treatment, we compared cells isolated from the lungs of mice in each group. Compared with cells from hypoxic vehicle-treated mice, those from hypoxic EN460-treated mice showed greater relative total segment length and relative node number in the tube formation assay, together with improved wound closure (Figure 6A–B, Figure S16, Table S9). Ero1α, PDI, ATF4, CHOP, and cleaved caspase-3 levels, as well as the p-eIF2α/eIF2α ratio, were higher in lung endothelial cells from hypoxic vehicle-treated mice than in those from normoxic vehicle controls. Each measure was lower in cells isolated from hypoxic EN460-treated mice (Figure 6C, Figure S17, Table S9), and the apoptotic fraction was significantly lower (Figure 6D, Table S9).

**Figure 6.**
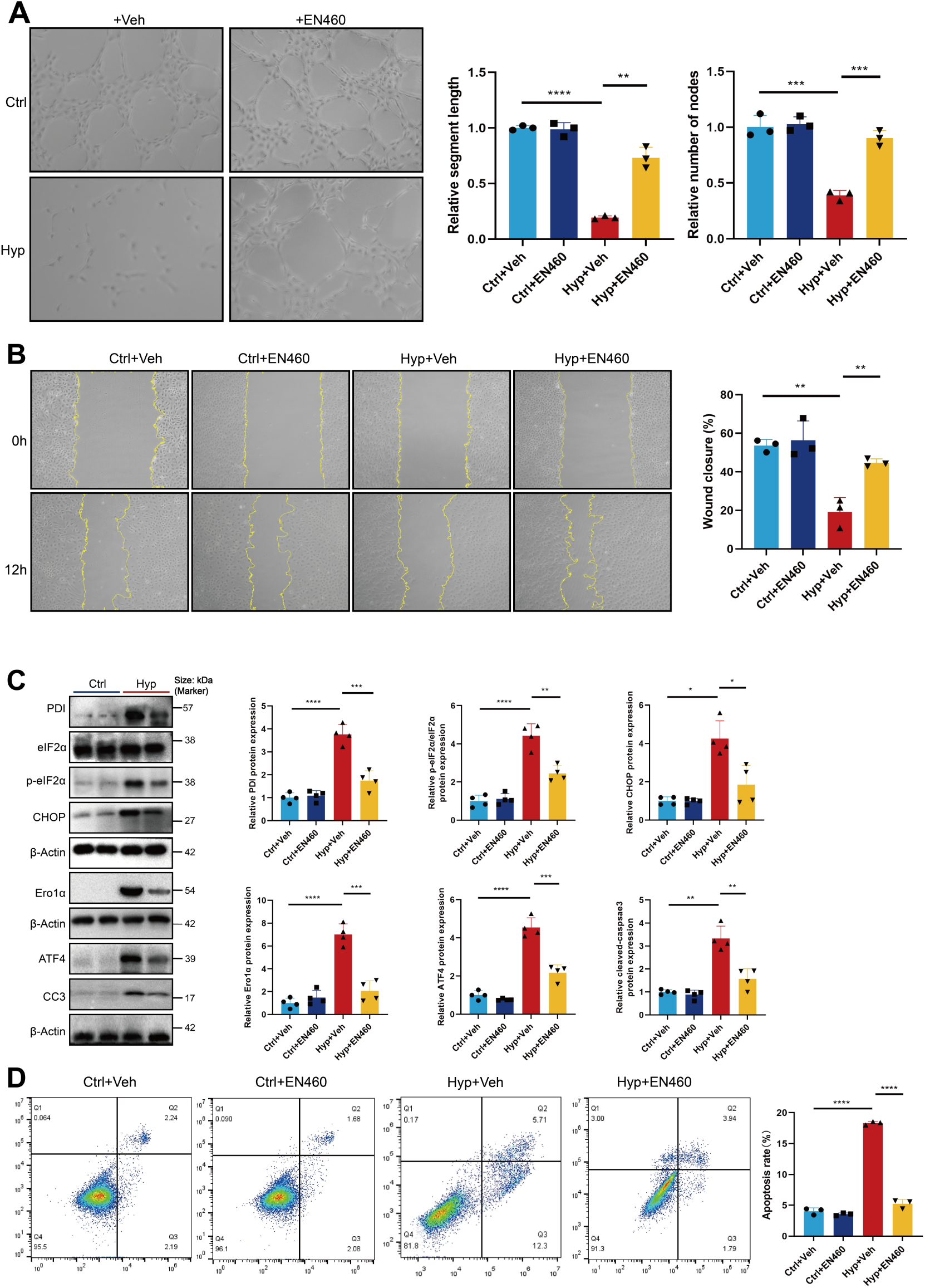
Ex vivo measurements in endothelial cells from EN460-treated mice. Endothelial cells were isolated from whole lungs of mice exposed to the respective oxygen conditions and treated in vivo with EN460 or vehicle, then identified by CD31 immunofluorescence without further hypoxia or EN460 treatment after isolation. The four group labels, Ctrl+Veh, Ctrl+EN460, Hyp+Veh, and Hyp+EN460, indicate the treatment received by the donor mice. (A) Relative total segment length and relative node number, n=3 per group. (B) Wound closure at 12 h, n=3 per group. (C) Western blots of PDI, Ero1α, ATF4, eIF2α, p-eIF2α, CHOP, and cleaved caspase-3, n=4 per group, with β-actin as the indicated loading control. (D) Total apoptotic fraction (Q2+Q3) measured by Annexin V-FITC/PI flow cytometry, n=3 per group. All n values refer to independent mice, each constituting one biological replicate. Protein measurements were normalized within each of two batches. Bar plots show mean±SD. *, P<0.05; **, P<0.01; ***, P<0.001; ****, P<0.0001

## Discussion

By comparing vascular origins, this study identified greater impairment of wound closure and tube formation in pulmonary arterial endothelium under the same hypoxic stimulus, a difference supported by cell type×hypoxia interactions. Rat and independent human transcriptomes both showed specific *ERO1A* responses to hypoxia in pulmonary arteries, while interventions targeting *Epas1* and *Ero1a* in hypoxic rPAEC were associated with Ero1α expression and stress and apoptosis phenotypes, respectively. EN460 treatment in chronically hypoxic mice was accompanied by improvements in pulmonary hemodynamics, right ventricular hypertrophy, and pulmonary vascular remodeling, with corresponding functional and apoptotic differences retained in endothelial cells isolated from those mice. These observations connect vascular endothelial heterogeneity with oxidative folding-associated hypoxic injury at both cellular and organ levels.

HIF-2α, encoded by *EPAS1*, has been shown to participate in pulmonary vascular oxygen sensing and remodeling. Cowburn et al. linked pulmonary endothelial HIF-2α to arginase and nitric oxide homeostasis ^22^, whereas Dai et al. identified HIF-2α-dependent remodeling signals in a PHD2-deficient model ^23^. Extending this background to *ERO1A* expression regulation, this study found that *Epas1* silencing reduced Ero1α protein in hypoxic rPAEC, while human promoter reporters implicated the tested HRE-like sites in *EPAS1*-associated responses. ChIP-qPCR provided chromatin-association evidence at the target regions, complemented by local locus signals from rat CUT&Tag in a separate cellular system. By assessing different levels of regulation, these experiments support a relationship between *EPAS1* and *ERO1A* expression.

The biochemical function of Ero1α makes it a plausible candidate linking hypoxia to endoplasmic reticulum proteostasis. The ERO1–PDI oxidative folding cycle uses molecular oxygen as an electron acceptor to promote protein disulfide bond formation in association with the cellular redox environment ^26^. Previous studies have demonstrated HIF-1α-dependent regulation of *ERO1A* in human umbilical vein endothelial cells (HUVECs). Homocysteine promotes the recruitment of HIF-1α to the *ERO1A* promoter, while Ero1α reduction attenuates ER oxidative stress and inflammation in vitro and alleviates vascular injury in hyperhomocysteinemic mice ^39^. In models of ischemia–reperfusion injury, endothelial SIRT6 deficiency has also been shown to increase *ERO1A* transcription through HIF-1α- and p300-dependent mechanisms. Moreover, *Ero1a* silencing attenuates ER stress, inflammation, apoptosis, and alterations in endothelial permeability ^40^. Given the prominent involvement of *ERO1A* in several cardiovascular disease contexts, we further investigated hypoxia-induced *ERO1A* expression in pulmonary vascular endothelium and combined bioinformatic analyses with experimental validation to characterize the downstream pathways and cellular functional consequences associated with this hypoxic response.

The functional implications of *ERO1A* perturbation are strongly dependent on cellular context. In 2025, Hao et al. reported that Ero1α supports hypoxia-associated proliferation, migration, and apoptosis resistance in rat pulmonary arterial smooth muscle cells, while Ero1α reduction attenuates hypoxia- and monocrotaline-induced pulmonary hypertension ^33^. The focus here was pulmonary arterial endothelium, in which effective reduction of *Ero1a* in hypoxic rPAEC was accompanied by decreases in both stress-related proteins and apoptosis. Rather than being contradictory, these findings concern different cellular fates, contrasting abnormal smooth muscle expansion and survival with hypoxic endothelial injury. Given the associations of Ero1α with secretory adaptation and survival in other hypoxic cell models, the direction of Ero1α effects is likely to depend on cellular function, folding demand, and the state of persistent stress ^28,29^. This distinction defines the contribution of the endothelial findings relative to previous smooth muscle studies.

When cells encounter an increased endoplasmic reticulum load, eIF2α phosphorylation and ATF4- and CHOP-associated programs regulate translation and stress outcomes, with persistent disruption of homeostasis potentially linking these responses to cell death ^31,32^. In this study, enrichment of ERO1/PDI and UPR gene sets in the cell type×hypoxia interaction ranking suggested origin-associated transcriptional features of oxidative folding and stress. In GSEA, the ROS/redox and CHOP/apoptosis gene sets did not meet the adjusted threshold, indicating that the transcriptomic evidence did not encompass every prespecified injury pathway. Subsequent experiments showed elevated stress-related markers and cleaved caspase-3 in hypoxic rPAEC, with reductions in a subset of these markers and in the apoptotic fraction measured by flow cytometry after *Ero1a* silencing. These results support the involvement of *ERO1A* in stress responses and the regulation of apoptosis in hypoxic pulmonary arterial endothelium.

The in vivo EN460 findings complement the cellular experiments at the pathophysiological level. In chronically hypoxic mice, EN460 treatment was associated with improvements in endpoints including RVSP, right ventricular hypertrophy, echocardiographic function, and pulmonary arteriolar wall thickness, while endothelial cells isolated from their lungs retained better tube formation and wound closure with lower stress and apoptosis indices under standardized ex vivo conditions. These findings show corresponding improvements in pulmonary circulation, vascular structure, and ex vivo endothelial function following in vivo treatment with the Ero1α inhibitor EN460.

Nevertheless, the present study has several limitations. Because EN460, used here as an Ero1α inhibitor, is thiol-reactive and has activity against other FAD-associated enzymes, the phenotypes observed after systemic administration cannot be attributed directly to endothelial Ero1α-specific inhibition ^41,42^. Disease severity was not measured before dosing in the animal model, so endpoint improvements cannot be interpreted as reversal of established pulmonary hypertension.

In conclusion, we identify preferential hypoxic induction of *ERO1A* in pulmonary arterial endothelium, with evidence of regulation by HIF-2α. *Ero1a* silencing attenuated endoplasmic reticulum stress responses and apoptosis in hypoxic pulmonary arterial endothelial cells, while EN460 treatment improved pulmonary hemodynamics and reduced vascular remodeling in chronically hypoxic mice. These findings support a role for Ero1α in hypoxic endothelial injury and warrant further investigation of selective Ero1α inhibition in hypoxic pulmonary hypertension.

## List of abbreviations

PAH: Pulmonary arterial hypertension
PH: Pulmonary hypertension
AOD: Average optical density
CI: Confidence interval
Ctrl: Normoxic control
HPAEC: Human pulmonary artery endothelial cell
Hyp: Hypoxia; Hypoxic treatment group
LV: Left ventricle
Mut: Mutant
rMAEC: Rat mesenteric artery endothelial cell
rPAEC: Rat pulmonary artery endothelial cell
Veh: Vehicle
HRE: Hypoxia response element
SD: Standard deviation

## Author Contributions

J. Wang and S. Cao initiated and supervised the project. R. Wu performed the animal and cell experiments, performed the bioinformatics analyses and drafted the manuscript. R.X. Wu and H. Yan prepared and illustrated the figures. Y. Dong and Y. Zhang contributed to the cell experiments. All authors reviewed, edited, and approved the final manuscript.

## Sources of Funding

This work was supported by Major Project of Guangzhou National Laboratory (Grant No. 2023A02013), the National Natural Science Foundation of China (Grant No. 82120108001) and Noncommunicable Chronic Diseases-National Science and Technology Major Project (Grant No. 2023ZD0516800).

## Disclosures

None.

## Supplemental Material

Supplemental Methods

Figures S1-S17

Tables S1-S9

Major Resources Table

Animal Experimental Reporting

## Notes

### Competing Interest Statement

The authors have declared no competing interest.

## References

1. Kovacs G, Bartolome S, Denton CP, Gatzoulis MA, Gu S, Khanna D, Badesch D, Montani D. Definition, classification and diagnosis of pulmonary hypertension. Eur Respir J. 2024;64. doi: 10.1183/13993003.01324-2024

2. Shlobin OA, Adir Y, Barbera JA, Cottin V, Harari S, Jutant EM, Pepke-Zaba J, Ghofrani HA, Channick R. Pulmonary hypertension associated with lung diseases. Eur Respir J. 2024;64. doi: 10.1183/13993003.01200-2024

3. Kularatne M, Gerges C, Jevnikar M, Humbert M, Montani D. Updated Clinical Classification and Hemodynamic Definitions of Pulmonary Hypertension and Its Clinical Implications. J Cardiovasc Dev Dis. 2024;11. doi: 10.3390/jcdd11030078

4. Nakamura K, Akagi S, Ejiri K, Taya S, Saito Y, Kuroda K, Takaya Y, Toh N, Nakayama R, Katanosaka Y, et al. Pathophysiology of Group 3 Pulmonary Hypertension Associated with Lung Diseases and/or Hypoxia. Int J Mol Sci. 2025;26. doi: 10.3390/ijms26020835

5. Humbert M, Kovacs G, Hoeper MM, Badagliacca R, Berger RMF, Brida M, Carlsen J, Coats AJS, Escribano-Subias P, Ferrari P, et al. 2022 ESC/ERS Guidelines for the diagnosis and treatment of pulmonary hypertension. Eur Respir J. 2023;61. doi: 10.1183/13993003.00879-2022

6. Guignabert C, Aman J, Bonnet S, Dorfmuller P, Olschewski AJ, Pullamsetti S, Rabinovitch M, Schermuly RT, Humbert M, Stenmark KR. Pathology and pathobiology of pulmonary hypertension: current insights and future directions. Eur Respir J. 2024;64. doi: 10.1183/13993003.01095-2024

7. Marinho Y, Villarreal ES, Loya O, Oliveira SD. Mechanisms of lung endothelial cell injury and survival in pulmonary arterial hypertension. Am J Physiol Lung Cell Mol Physiol. 2024;327:L972–L983. doi: 10.1152/ajplung.00208.2024

8. Pei Y, Ren D, Yin Y, Shi J, Ai Q, Hao W, Luo X, Zhang C, Zhao Y, Bai C, et al. Endothelial FUNDC1 Deficiency Drives Pulmonary Hypertension. Circ Res. 2025;136:e1–e19. doi: 10.1161/CIRCRESAHA.124.325156

9. Paudel SS, Singh N, Tambe DT, Borchert GM, Collins SA, Healey TT, Huang L, Jiao Z, Harrington EO, Stevens T, et al. Pulmonary Artery Endothelial Cells from Patients with Pulmonary Arterial Hypertension Exhibit Heterogeneous Responses to Their Mechanical Microenvironment. Am J Respir Cell Mol Biol. 2025;72:109–112. doi: 10.1165/rcmb.2024-0248LE

10. Ramadhiani R, Ikeda K, Miyagawa K, Ryanto GRT, Tamada N, Suzuki Y, Kirita Y, Matoba S, Hirata KI, Emoto N. Endothelial cell senescence exacerbates pulmonary hypertension by inducing juxtacrine Notch signaling in smooth muscle cells. iScience. 2023;26:106662. doi: 10.1016/j.isci.2023.106662

11. Luo XY, Li XC, Fu X, Tian YY, Li XY, Zhang Z, Chen AF. Endoplasmic Reticulum Stress-Induced Endothelial Cell Pyroptosis Contributes to Pulmonary Vascular Remodeling and Pulmonary Arterial Hypertension via IRE1alpha/Caspase-3/GSDME Pathway. J Am Heart Assoc. 2026;15:e043577. doi: 10.1161/JAHA.125.043577

12. Murugesan P, Zhang Y, Zhang M, Zhang Y, Cai H. eNOS Uncoupling-ER Stress-Mitochondrial Dysfunction Axis in the Development of Pulmonary Hypertension. JACC Basic Transl Sci. 2026;11:101512. doi: 10.1016/j.jacbts.2026.101512

13. Lv W, Gu X, Zeng L, Liu K, Li Y, Chen X, Zhang X, Zhou X, He J, Dai Y, et al. Endothelial SMAD4 Deficiency Promotes Pulmonary Hypertension by Impairing Cell Adhesion and Extracellular Matrix Organization. Hypertension. 2025;82:1175–1191. doi: 10.1161/HYPERTENSIONAHA.124.22782

14. Mitra A, Agarwal S, Chakraborty A, Zhong BL, Heo L, Roy A, Bankar A, Pacheco A, Auer N, Dunn A, et al. Loss of ROR2 Tyrosine Kinase Receptor Is Associated With Endothelial Dysfunction in PAH via Inappropriate Integrin beta1 Activation. Hypertension. 2026;83:e25881. doi: 10.1161/HYPERTENSIONAHA.125.25881

15. Jambusaria A, Hong Z, Zhang L, Srivastava S, Jana A, Toth PT, Dai Y, Malik AB, Rehman J. Endothelial heterogeneity across distinct vascular beds during homeostasis and inflammation. Elife. 2020;9. doi: 10.7554/eLife.51413

16. Schupp JC, Adams TS, Cosme C, Jr., Raredon MSB, Yuan Y, Omote N, Poli S, Chioccioli M, Rose KA, Manning EP, et al. Integrated Single-Cell Atlas of Endothelial Cells of the Human Lung. Circulation. 2021;144:286–302. doi: 10.1161/CIRCULATIONAHA.120.052318

17. Mora Massad K, Dai Z, Petrache I, Ventetuolo CE, Lahm T. Lung endothelial cell heterogeneity in health and pulmonary vascular disease. Am J Physiol Lung Cell Mol Physiol. 2025;328:L877–L884. doi: 10.1152/ajplung.00296.2024

18. Zhao H, Chakinala MM, Fallon MB, Lin SM, Lee JS, Dai Z. Endothelial Heterogeneity in Pulmonary Hypertension. Arterioscler Thromb Vasc Biol. 2026;46:3–16. doi: 10.1161/ATVBAHA.125.322482

19. Feng H, Lai J, Yang X, Cui X, Mo S, Feng Y, Chen Q, Zhong B, Lu W, Chen Y, et al. Integrated Single-Cell Atlas Reveals Cross-Subtype Heterogeneity in Human Pulmonary Hypertension. Arterioscler Thromb Vasc Biol. 2026;46:e324594. doi: 10.1161/ATVBAHA.126.324594

20. Wang S, Wang Y, Liu C, Xu G, Gao W, Hao J, Zhang M, Wu G, Yang Y, Huang J, et al. EPAS1 (Endothelial PAS Domain Protein 1) Orchestrates Transactivation of Endothelial ICAM1 (Intercellular Adhesion Molecule 1) by Small Nucleolar RNA Host Gene 5 (SNHG5) to Promote Hypoxic Pulmonary Hypertension. Hypertension. 2021;78:1080–1091. doi: 10.1161/HYPERTENSIONAHA.121.16949

21. Liu B, Yi D, Xia X, Ramirez K, Zhao H, Cao Y, Tripathi A, Dong R, Gao A, Ding H, et al. General Capillary Endothelial Cells Undergo Reprogramming Into Arterial Endothelial Cells in Pulmonary Hypertension Through HIF-2alpha/Notch4 Pathway. Circulation. 2024;150:414–417. doi: 10.1161/CIRCULATIONAHA.123.067981

22. Cowburn AS, Crosby A, Macias D, Branco C, Colaco RD, Southwood M, Toshner M, Crotty Alexander LE, Morrell NW, Chilvers ER, et al. HIF2alpha-arginase axis is essential for the development of pulmonary hypertension. Proc Natl Acad Sci U S A. 2016;113:8801–8806. doi: 10.1073/pnas.1602978113

23. Dai Z, Li M, Wharton J, Zhu MM, Zhao YY. Prolyl-4 Hydroxylase 2 (PHD2) Deficiency in Endothelial Cells and Hematopoietic Cells Induces Obliterative Vascular Remodeling and Severe Pulmonary Arterial Hypertension in Mice and Humans Through Hypoxia-Inducible Factor-2alpha. Circulation. 2016;133:2447–2458. doi: 10.1161/CIRCULATIONAHA.116.021494

24. He F, Ge X, Liu X. Endoplasmic reticulum oxidoreductin 1alpha as a potential therapeutic target in diseases: from oxidative protein folding to pathophysiological mechanisms. Front Pharmacol. 2025;16:1709284. doi: 10.3389/fphar.2025.1709284

25. Oliveira PVS, De Bessa TC, Laurindo FRM. Endoplasmic Reticulum Redoxome: Protein Folding and Beyond. Biochemistry. 2026;65:1–30. doi: 10.1021/acs.biochem.5c00527

26. Tu BP, Weissman JS. The FAD- and O(2)-dependent reaction cycle of Ero1-mediated oxidative protein folding in the endoplasmic reticulum. Mol Cell. 2002;10:983–994. doi: 10.1016/s1097-2765(02)00696-2

27. Ogura J, Fujii J, Yamaguchi H. Oxidative protein folding and Ca(2+) homeostasis under redox control. Cell Mol Life Sci. 2026;83. doi: 10.1007/s00018-026-06263-5

28. Gess B, Hofbauer KH, Wenger RH, Lohaus C, Meyer HE, Kurtz A. The cellular oxygen tension regulates expression of the endoplasmic oxidoreductase ERO1-Lalpha. Eur J Biochem. 2003;270:2228–2235. doi: 10.1046/j.1432-1033.2003.03590.x

29. May D, Itin A, Gal O, Kalinski H, Feinstein E, Keshet E. Ero1-L alpha plays a key role in a HIF-1-mediated pathway to improve disulfide bond formation and VEGF secretion under hypoxia: implication for cancer. Oncogene. 2005;24:1011–1020. doi: 10.1038/sj.onc.1208325

30. Koritzinsky M, Levitin F, van den Beucken T, Rumantir RA, Harding NJ, Chu KC, Boutros PC, Braakman I, Wouters BG. Two phases of disulfide bond formation have differing requirements for oxygen. J Cell Biol. 2013;203:615–627. doi: 10.1083/jcb.201307185

31. Marciniak SJ, Yun CY, Oyadomari S, Novoa I, Zhang Y, Jungreis R, Nagata K, Harding HP, Ron D. CHOP induces death by promoting protein synthesis and oxidation in the stressed endoplasmic reticulum. Genes Dev. 2004;18:3066–3077. doi: 10.1101/gad.1250704

32. Han J, Back SH, Hur J, Lin YH, Gildersleeve R, Shan J, Yuan CL, Krokowski D, Wang S, Hatzoglou M, et al. ER-stress-induced transcriptional regulation increases protein synthesis leading to cell death. Nat Cell Biol. 2013;15:481–490. doi: 10.1038/ncb2738

33. Hao X, Li H, Zeng Q, Cheng Z, Jiang H. Ero1a, the most strongly hypoxia-induced protein in PASMCs, promotes the development of hypoxia- and monocrotaline-induced pulmonary hypertension in rats. Life Sci. 2025;376:123754. doi: 10.1016/j.lfs.2025.123754

34. Love MI, Huber W, Anders S. Moderated estimation of fold change and dispersion for RNA-seq data with DESeq2. Genome Biol. 2014;15:550. doi: 10.1186/s13059-014-0550-8

35. Alba GA, Samokhin AO, Wang RS, Zhang YY, Wertheim BM, Arons E, Greenfield EA, Lundberg Slingsby MH, Ceglowski JR, Haley KJ, et al. NEDD9 Is a Novel and Modifiable Mediator of Platelet-Endothelial Adhesion in the Pulmonary Circulation. Am J Respir Crit Care Med. 2021;203:1533–1545. doi: 10.1164/rccm.202003-0719OC

36. Robinson MD, McCarthy DJ, Smyth GK. edgeR: a Bioconductor package for differential expression analysis of digital gene expression data. Bioinformatics. 2010;26:139–140. doi: 10.1093/bioinformatics/btp616

37. Subramanian A, Tamayo P, Mootha VK, Mukherjee S, Ebert BL, Gillette MA, Paulovich A, Pomeroy SL, Golub TR, Lander ES, et al. Gene set enrichment analysis: a knowledge-based approach for interpreting genome-wide expression profiles. Proc Natl Acad Sci U S A. 2005;102:15545–15550. doi: 10.1073/pnas.0506580102

38. Kaya-Okur HS, Wu SJ, Codomo CA, Pledger ES, Bryson TD, Henikoff JG, Ahmad K, Henikoff S. CUT&Tag for efficient epigenomic profiling of small samples and single cells. Nat Commun. 2019;10:1930. doi: 10.1038/s41467-019-09982-5

39. Wu X, Zhang L, Miao Y, Yang J, Wang X, Wang CC, Feng J, Wang L. Homocysteine causes vascular endothelial dysfunction by disrupting endoplasmic reticulum redox homeostasis. Redox Biol. 2019;20:46–59. doi: 10.1016/j.redox.2018.09.021

40. Guo Z, Yu X, Zhao S, Zhong X, Huang D, Feng R, Li P, Fang Z, Hu Y, Zhang Z, et al. SIRT6 deficiency in endothelial cells exacerbates oxidative stress by enhancing HIF1alpha accumulation and H3K9 acetylation at the Ero1alpha promoter. Clin Transl Med. 2023;13:e1377. doi: 10.1002/ctm2.1377

41. Blais JD, Chin KT, Zito E, Zhang Y, Heldman N, Harding HP, Fass D, Thorpe C, Ron D. A small molecule inhibitor of endoplasmic reticulum oxidation 1 (ERO1) with selectively reversible thiol reactivity. J Biol Chem. 2010;285:20993–21003. doi: 10.1074/jbc.M110.126599

42. Hayes KE, Batsomboon P, Chen WC, Johnson BD, Becker A, Eschrich S, Yang Y, Robart AR, Dudley GB, Geldenhuys WJ, et al. Inhibition of the FAD containing ER oxidoreductin 1 (Ero1) protein by EN-460 as a strategy for treatment of multiple myeloma. Bioorg Med Chem. 2019;27:1479–1488. doi: 10.1016/j.bmc.2019.02.016

